# Structure of the nervous system in the Stauromedusae *Haliclystus sanjuanensis* (Staurozoa, Cnidaria)

**DOI:** 10.64898/2026.12.29.777333

**Authors:** Tigran P. Norekian, Leonid L. Moroz

**Author notes:** **Corresponding author:** Leonid L. Moroz.

## Abstract

Staurozoa is a poorly understood class of cnidarians, yet it is critical for reconstructing life-history transitions between polyps and medusae, particularly given the unique morphology and lifestyles of Stauromedusae as benthic organisms with complex behaviors. Here, we use α-tubulin and FMRFamide immunohistochemistry to map neural systems in *Haliclystus sanjuanensis* from the Northern Pacific. We describe two distinct, partially overlapping neural subsystems, with a high density of neuronal elements throughout the body. Some areas showed higher neural concentrations such as calyx margin and secondary tentacles. In most areas, both α-tubulin and RFamide immunoreactive subpopulations were present, although RFamide-immunoreactive neural elements were often associated with sensory elements, formed a dense mesh of immunoreactive neurons at the anchor base and were dominant in the neural network at the base of the secondary tentacles. Tubulin-immunoreactive neural nets are broadly distributed and show substantial differences from hydrozoan neural systems, emphasizing their divergence. The resulting morphological atlases of neural elements extend previous studies and provide a foundation for further molecular and physiological analyses of the cellular bases of behavior in these enigmatic cnidarians.

## 1 INTRODUCTION

The phylum Cnidaria is the sister group to Bilateria and comprises three superclades: free-living Anthozoa (2 classes of benthic animals); Medusozoa (4 classes of both pelagic and benthic animals); and parasitic Endocnidozoa (Mixozoa; see Canning and Okamura, 2004), which includes three lineages of obligate parasites that secondarily lost their neural and muscular systems as well as other organs and tissues. Beyond factors driving the origin of parasitism in cnidarians, the most prominent evolutionary events were transitions from pelagic to medusozoan lifestyles. However, phylogenetic relationships among medusozoan classes remain controversial (Santander et al., 2022). Analyses of mitochondrial genomes suggest that Staurozoa represent the most basal medusozoan lineage (Ling et al., 2023; Feng et al., 2023; Kayal et al., 2013), whereas nuclear phylogenomic reconstructions (Macias-Muñoz et al., 2025; DeBiasse et al., 2024; Zapata et al., 2015) propose Hydrozoa (with polyp-medusa alternation of life cycles) as the sister lineage to the clade comprising early-branching benthic Staurozoa and the Scyphozoa+Cubozoa clade (as two classes that secondarily lost polyp stages). It was proposed that transitions from benthic to pelagic or medusoid lifestyles occurred at least eight times independently (Boosten et al., 2025) and resulted in dramatic reconfiguration of both the muscular and neural systems in each case.

Across these evolutionary transitions, the class Staurozoa (∼50 known species of stalked jellyfish or Sauromedusae; Miranda et al., 2016a,b; Miranda et al., 2017; Eckelbarger and Larson, 1993) occupies a critical position. Representatives of this lineage have evolved a distinct body plan characterized by highly mobile, highly muscular polyps with complex sensorimotor organization and behaviors (Miranda and Collins, 2019; Gwilliam, 1960). Westlake and Page (2017) expanded on classical studies (Kassianow, 1901) and pioneered the systematic morphological description of neuromuscular systems in two staurozoan genera *Manania* and *Haliclystus*, revealing that their muscular systems share characteristics of both scyphopolyps and pelagic medusae in the class Scyphozoa. In contrast, nerve nets are more polyp-like, and marginal concentrations of the net associated with tentacles may facilitate a richer behavioral repertoire in staurozoans than in hydrozoan polyps. Here, we expand this analysis using *Haliclystus sanjuanensis* as a highly abundant reference species from the Northern Pacific and compare the observed neuronal architecture with that of hydrozoan medusae studied using the same methods (Norekian and Moroz, 2020, 2026a,b). We confirm that staurozoan neuromuscular systems differ distinctly between cnidarian classes and between polyps and medusae.

## 2 MATERIALS AND METHODS

### 2.1 Animals

Adult specimens of *Haliclystus sanjuanensis* (Mills et al., 2023) were collected from tide pools in the Northwest Pacific Ocean near the shore of San Juan Island at the lowest tide and held in tanks with continuously circulating seawater at 10°C–12°C. Experiments were conducted at Friday Harbor Laboratories at the University of Washington during the spring, summer, and fall. The total number of animals used in this study was 28.

### 2.2 Immunocytochemistry and Phalloidin staining

Animals were fixed overnight (about 12 hours) in 4% paraformaldehyde in 0.1 M phosphate-buffered saline (PBS) at +5 °C and then washed for 4 hours with several PBS rinses. Adult animals were then dissected into several pieces to make the tissue manageable for confocal microscopy. The dissected tissues were pre-incubated in a blocking solution of 6% goat serum in PBS containing 0.02% Triton X-100 (PBT) for 10-12 hours. The samples were incubated for 48 hours at +5 °C with primary antibodies diluted in 6% goat serum to a final dilution of 1:100. We used the rat monoclonal antibody (AbD Serotec Cat# MCA77G, RRID: AB_325003), which recognizes the alpha subunit of tubulin and specifically binds tyrosylated tubulin (Wehland and Willingham, 1983; Wehland et al., 1983). The dissected tissues were washed for 8-10 hours in PBS and then incubated for 24 hours with secondary goat anti-rat IgG antibodies conjugated to Alexa Fluor 488 (Molecular Probes, Invitrogen, Cat# A11006, RRID: AB_141373) at a final dilution of 1:80.

In double-labeling experiments, after incubation with the anti-α-tubulin antibody and a few PBS washes, we used antibody against FMRFamide (rabbit polyclonal; Millipore, Sigma, Cat# AB15348, RRID: AB_805291) diluted in 6% goat serum at a final dilution of 1:100 for about 48 hours. After several PBS rinses over 10–12 hours, the tissues were transferred for 24 hours to a secondary goat anti-rabbit IgG antibody (Alexa Fluor 568 conjugated; ThermoFisher, Catalog# A-11011; RRID: AB_143157) and a goat anti-rat IgG antibody for tubulin at a final dilution of 1:80.

To label the muscle fibers, we used the well-known marker phalloidin (Alexa Fluor 568 phalloidin from Molecular Probes), which binds to F-actin (Wulf et al., 1979). After washing in PBS following secondary antibody treatment, the samples were incubated in phalloidin solution (in PBS) for 8 to 10 hours at +5°C at a final dilution of 1:80, then subjected to several PBS rinses for more than 8 hours.

To stain the nuclei, the tissue was mounted in VECTASHIELD Antifade Mounting Medium with DAPI (Cat#H-2000). Some larger adult tissues were also mounted in Fluorescent Mounting Media (KPL) on glass microscope slides. The slides were viewed on a Nikon Research Microscope Eclipse E800 using epi-fluorescence with standard TRITC and FITC filters, and recorded on a Nikon C1 confocal microscope.

### 2.2 Antibody specificity

The rat monoclonal antityrosinated alpha-tubulin antibody (clone YL1/2, isotype IgG2a) is raised against yeast tubulin (Serotec Cat #MCA77G; RRID: AB_325003). The epitope recognized by this antibody has been extensively characterized, including details on antibody specificity and relevant assays (Wehland and Willingham, 1983; Wehland et al., 1983). As reported by Wehland et al. (1983), this rat monoclonal antibody “reacts specifically with the tyrosylated form of brain alpha-tubulin from different species.” We have successfully used this anti-α-tubulin antibody to label neural systems in several ctenophore species (Norekian and Moroz, 2016, 2019, 2020, 2021), as well as the hydrozoan *Aglantha* and the siphonophore *Nanomia*, to label their nervous systems (Norekian and Moro, 2020, 2026). We also tested the specificity of immunostaining by omitting either the primary or the secondary antibody from the procedure. In both cases, we detected no labeling.

Anti-FMRFamide antibodies have been shown to label an entire family of RFamide neuropeptides, all of which are known to be present accross a diversity of neural systems across Metazoa (Greenberg et al., 1988; Grimmelikhuijzen and Spencer, 1984). Thus, we used an anti-FMRFamide antibody not to specifically localize FMRFamide, but as an additional marker of neural (peptidergic) elements. It worked well in our previous studies on *Aglantha* (Norekian and Moroz, 2020) and in our current investigation. As a control experiment, we omitted the primary or secondary antibodies from the protocol. No labeling was detected in either case. In addition, when other primary antibodies produced in rabbit replaced the anti-FMRFa antibody in the same protocol using the same chemicals, the labeling pattern was completely different.

## 3 RESULTS

### 3.1. Basic morphology of Stauromedusae

*Haliclystus sanjuanensis* is a benthic animal, typically attached to sea grasses or kelps in the intertidal zone. Figure 1 illustrates its basal morphology with the characteristic muscular stalk (peduncle) with an adhesive basal disc attached to the substrate, and an expanded oral part of the body called calyx. The calyx margin extends into eight elongated arms, each bearing several secondary tentacles at the distal end. Each secondary tentacle ends in a spherical knob called capitulum. Eight adhesive structures called anchors are connected to the calyx margin between neighboring arms. Anchors are developmentally modified from the primary tentacles (Miranda et al., 2016a,b) and serve as temporary substrate attachment pads during locomotion (such as somersaulting in *Hydra*) and for sensory perception. A short manubrium with a mouth is located in the center of the inner (subumbrella) surface of the calyx. The calyx and arms contain numerous gonads.

**Figure 1.**
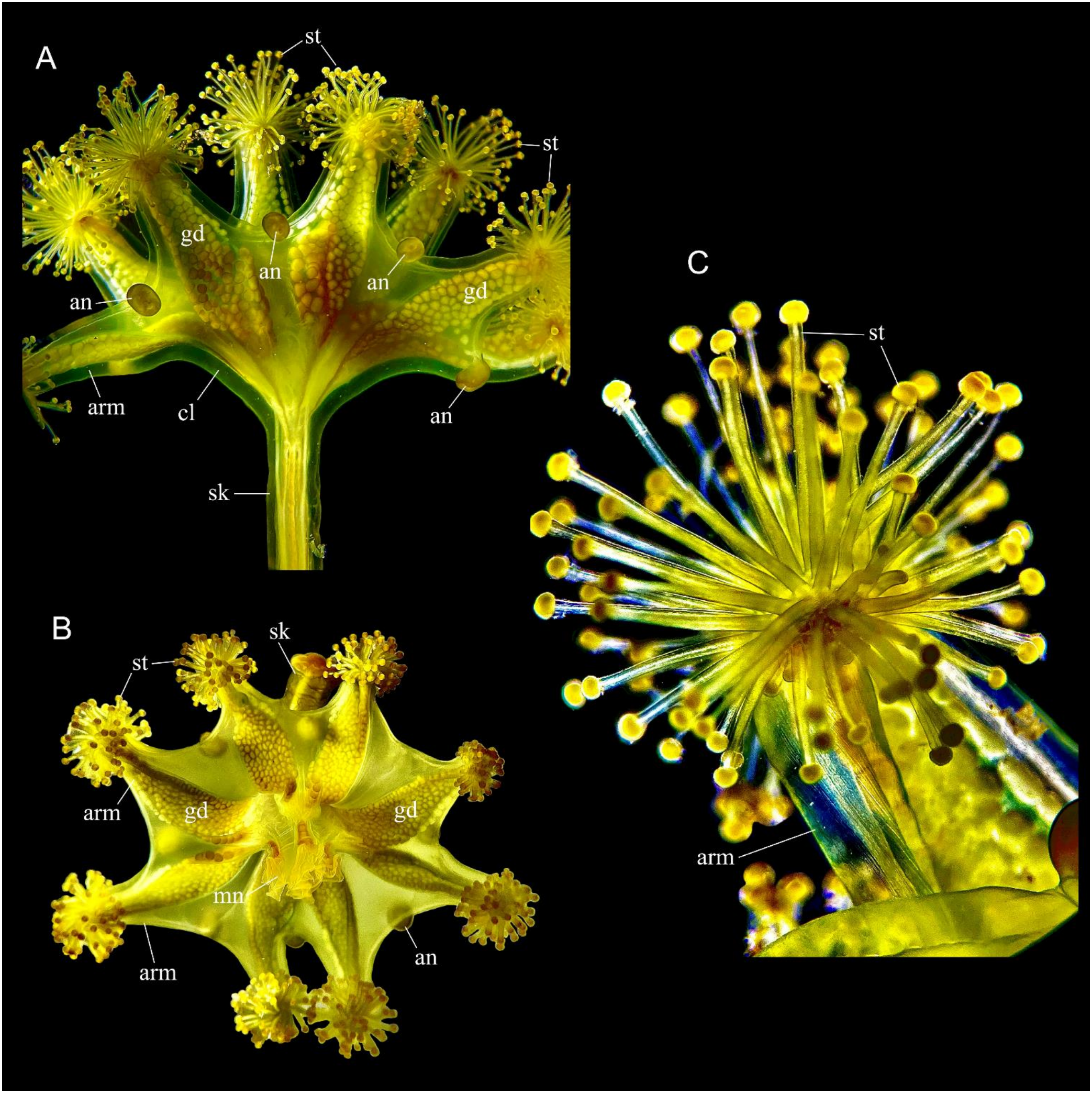
Photos of live *Haliclystus sanjuanensis* showing morphological details at different magnifications. **A** – Side view of the calyx (cl) and stalk (sk). **B** – Top view revealing the manubrium (mn). **C** – High-magnification view of the arm with a group of secondary tentacles (st). Abbreviations: an – anchor; cl – calyx; gd – gonads; mn – manubrium; sk – stalk; st – secondary tentacles.

The animal moves through repetitive cycles of attaching an anchor to the substrate and detaching the basal disc, and vice versa. Feeding and prey capture occur when small amphipods and nauplii adhere to secondary tentacles, which flex as the arm bends to deliver the food to the manubrium; or, in the case of large prey, the stalk can be bent, and the rim of the entire calyx can be anchored to the substrate with anchors over the food (Westlake and Page, 2017).

### 3.2. The neural system in the calyx: inside (subumbrella) and outside (exumbrella) body wall

The subumbrella region of the calyx is densely innervated by numerous neurons and their processes forming an irregular neural network labeled with tubulin antibodies (Fig. 2). The neural system was also immunoreactive to the FMRFa antibodies, although more neural elements appeared to be tubulin-ir than FMRFa-ir (Fig. 3). In general, the pattern of tubulin IR labeling was different than the pattern of FMRFa IR labeling. Although some of the neural processes were double-labeled, many others were tubulin-ir only or FMRFa-ir only (Fig.3). A noticeable portion of the neural system is associated with the distribution of the muscle bundles. For example, there is a bundle of marginal muscles encircling the entire calyx within its peripheral edge (see Westlake and Page, 2017). This area along the margin has a much denser neural network including both tubulin-ir and FMRFa-ir processes (Fig. 3A). The area next to the gonads, where the parallel fibers of interradial muscles are located, is characterized by numerous tubulin-ir and FMRFa-ir neural processes running in parallel in the same orientation (Fig. 3B; see Westlake and Page, 2017). Between the arms and the interradial muscles, the neural network represents a mesh of neural processes running in all possible directions, although FMRFa-ir network appears to be more directional (Fig. 3C).

**Figure 2.**
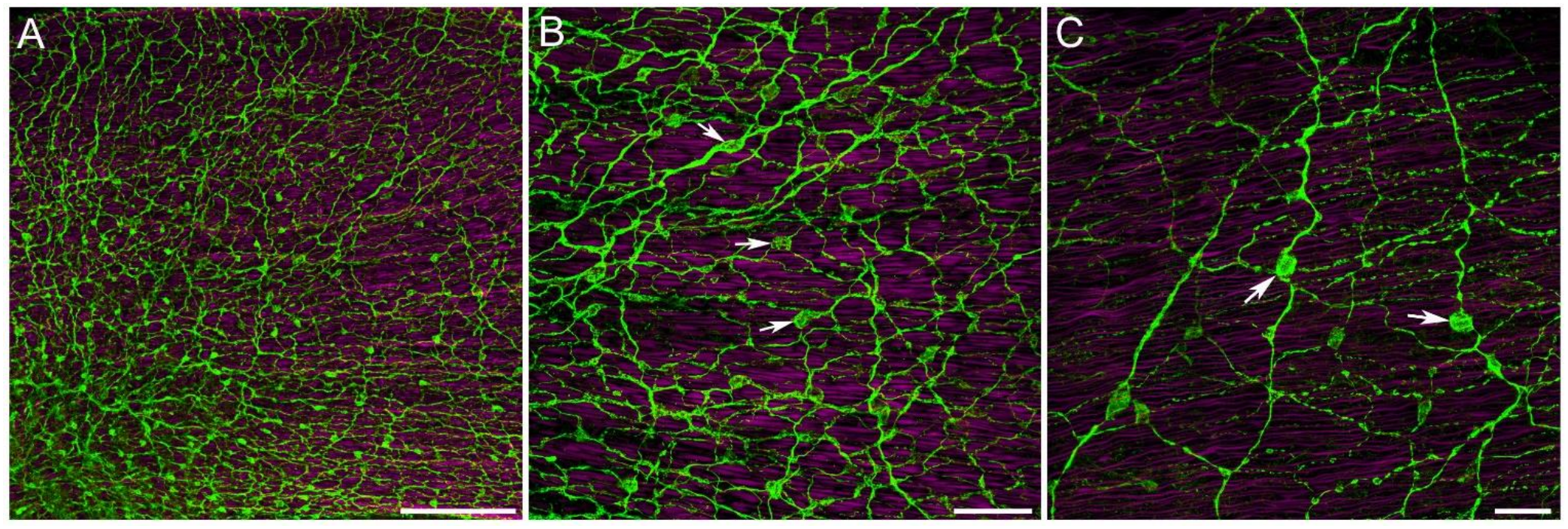
Dense neural network in the body wall within the calyx (subumbrella region) of *Haliclystus*. Magnification increases from **A** to **C**. Tubulin IR is shown in green. Phalloidin labels smooth muscle fibers in magenta. Arrows indicate neural cell bodies within the network. Scale bars: **A** - 100 µm; **B** - 40 µm; **C** - 20 µm.

**Figure 3.**
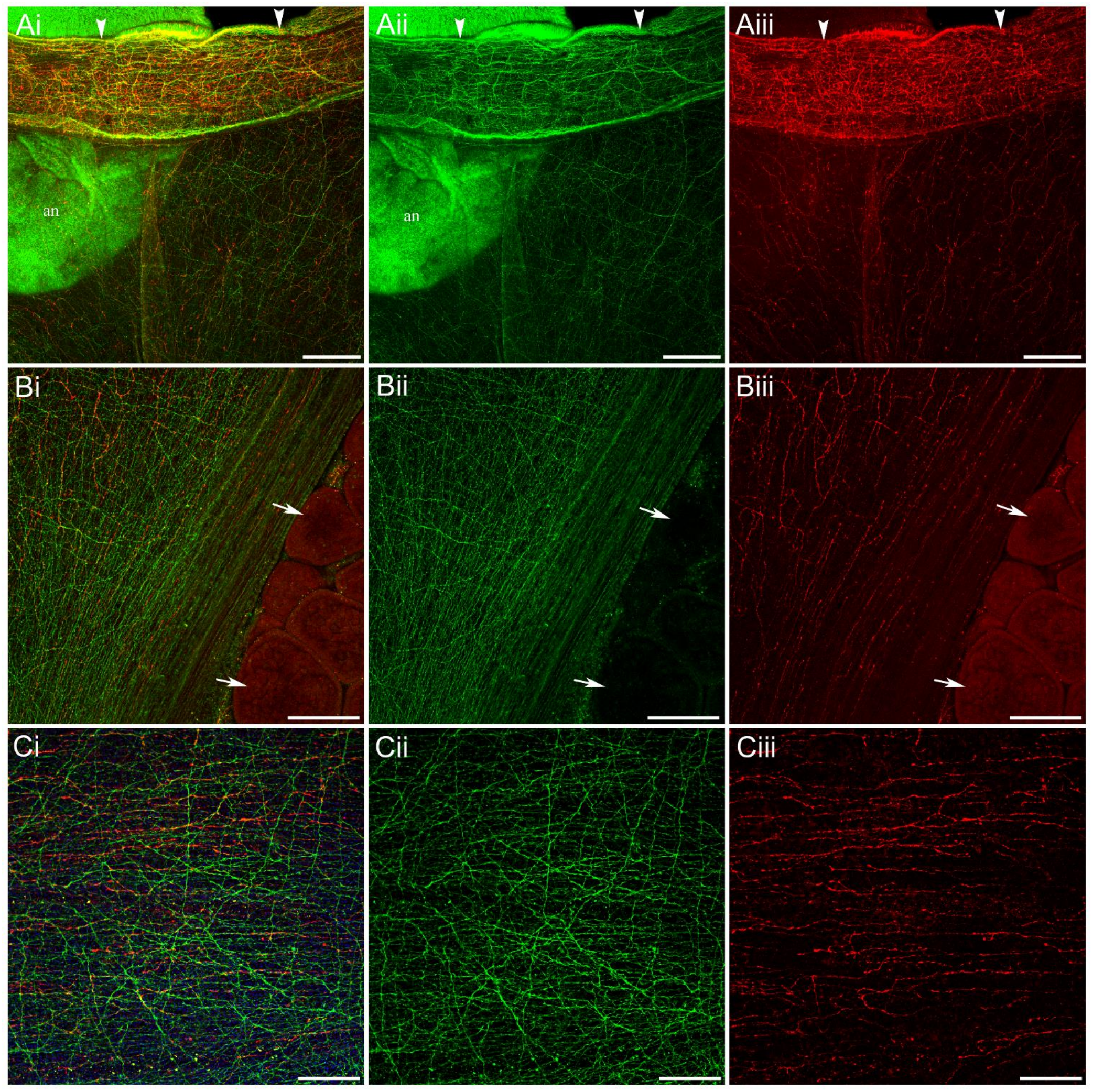
The entire subumbrella region of the calyx is densely innervated. Numerous tubulin-ir and FMRFa-ir neural processes cross the entire subumbrella region in different directions. The tubulin IR pattern does not completely match the FMRFa IR pattern. In addition, there are significantly more tubulin-ir processes than FMRFa-ir processes. **Ai** – The subumbrella region next to the calyx margin (arrowheads) near the anchor (*an*). **Aii** – The green channel of (Ai) shows the tubulin IR only; **Aiii** – red channel shows the FMRFa IR only. **Bi** – Subumbrella region near the gonads (arrows). **Bii** – The green channel of (**Bi**) shows tubulin IR only; **Biii** – red channel shows FMRFa IR only. **Ci, Cii, Ciii** – Higher magnification shows that many tubulin-IR processes in the subumbrella are not FMRFa-IR. Scale bars: **A, B** - 200 µm; **C** - 100 µm.

The exumbrella region of the calyx also contains neurons and neural processes labeled with tubulin and/or FMRFa antibodies (Fig. 4). However, they are significantly less numerous, more diffused and represent a loose and not-very-dense meshwork of neurons and their processes. Small round clusters of nematocytes, which are labeled with tubulin antibodies, is another noticeable feature of the exumbrella surface (Fig. 4B).

**Figure 4.**
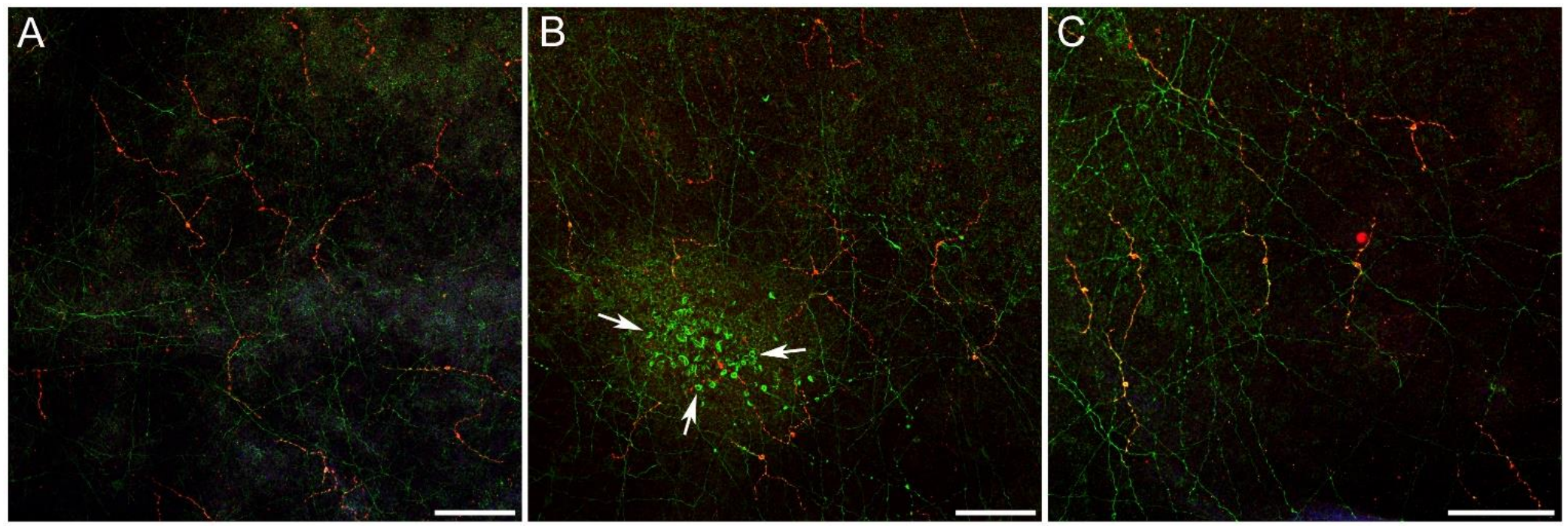
The exumbrella region of *Haliclystus* also contains tubulin-ir (green) and FMRFa-ir (red) processes and neurons. However, the exumbrella neural network was less dense and more diffuse than the subumbrella network. There were also more tubulin-ir processes than FMRFa-ir processes. Tubulin AB also labeled groups of nematocysts (arrows) on the exumbrella surface seen in **B**. Scale bars: **A, B, C** - 100 µm.

### 3.3. The neural system in the secondary tentacles

Secondary tentacles at the arm tips are instrumental in feeding behavior. They are highly sensitive, providing abundant input from potential food, and are very flexible, with numerous longitudinal muscles in the body wall whose contraction helps bring food to the manubrium (Westlake and Page, 2017). Predictably, the secondary tentacles are densely innervated, with many tubulin-ir neural processes running longitudinally along the muscle fibers and appearing embedded in the muscle layer (Fig. 5; see also Westlake and Page, 2017). Some neural branches extend laterally, connecting the longitudinal processes and forming a unified neural network. Along their entire length, the tentacles have sensory cells (presumably mechanosensory), whose cilia are labeled with phalloidin (Fig. 5G-H; similar mechanosensory cells we labeled with phalloidin in ctenophores (Norekian and Moroz, 2019a,b; 2020).

**Figure 5.**
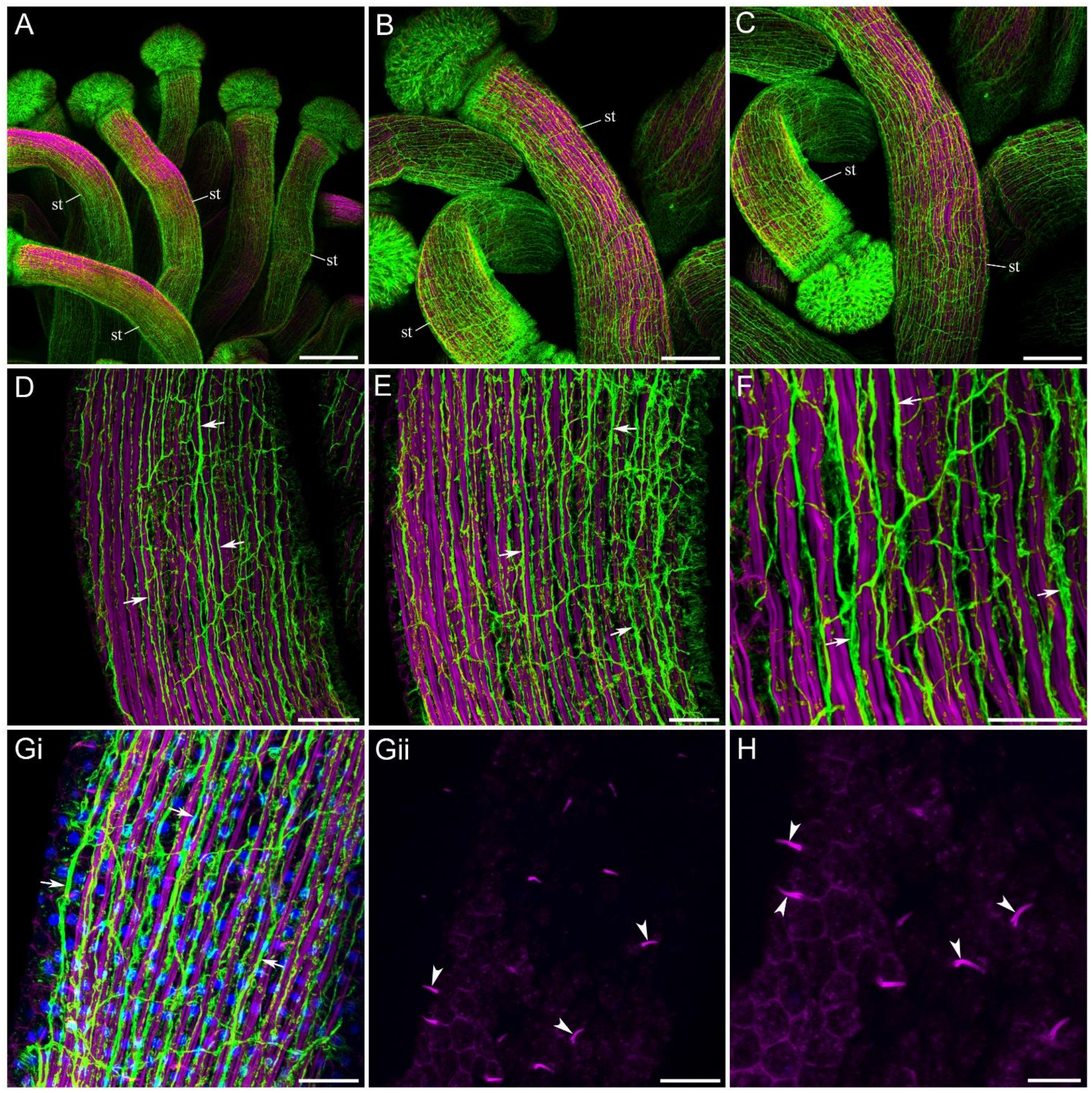
The secondary tentacles (st), grouped in tight clusters at the top of each arm, are densely innervated. These dense neural networks are labeled with anti-tubulin AB (green) and shown at different magnifications in **B**-**Gi**. Many neural processes (arrows) are longitudinally oriented and run from the base of each tentacle to its distal end. Phalloidin labels smooth, longitudinally oriented muscle fibers (magenta). Many longitudinally oriented neural processes run parallel to and adjacent to the smooth muscle fibers. **Gii**, **H** – Phalloidin also labels the sensory cilia (arrowheads) on the tentacle surface. **Gii** is a narrow optical section of the **Gi** at the tentacle surface, barely reaching the outer epithelial layer. **H** – is a higher magnification. Scale bars: **A** - 200 µm; **B, C** - 100 µm; **D** - 40 µm; **E** - 25 µm; **F, G** - 20 µm; **H** - 10 µm.

FMRFa IR also intensely labels the neural network in the secondary tentacles. As in the calyx, this FMRFa-ir neural population does not fully overlap with the tubulin-ir network, and the two patterns are clearly distinct (Fig. 6, 7C). In general, the tubulin-ir network is denser, with more neural processes labeled exclusively with tubulin antibodies, especially those running longitudinally along the tentacles. Some processes are double-labeled, while others are only FMRFa-ir (Fig.6C, 7C). Noticeably, FMRFa IR consistently labels neuronal cell bodies well, whereas tubulin IR better labels processes (Fig. 6C, 7C). The spherical knob at the end of each tentacle, the capitum, contains numerous small sensory cells distributed across its surface and labeled exclusively with FMRFa IR (Fig. 7A). At the same time, the entire capitum is intensely labeled with tubulin IR (Fig. 6, 7A) – presumably because it is packed with nematocysts, which are targeted by tubulin antibodies.

**Figure 6.**
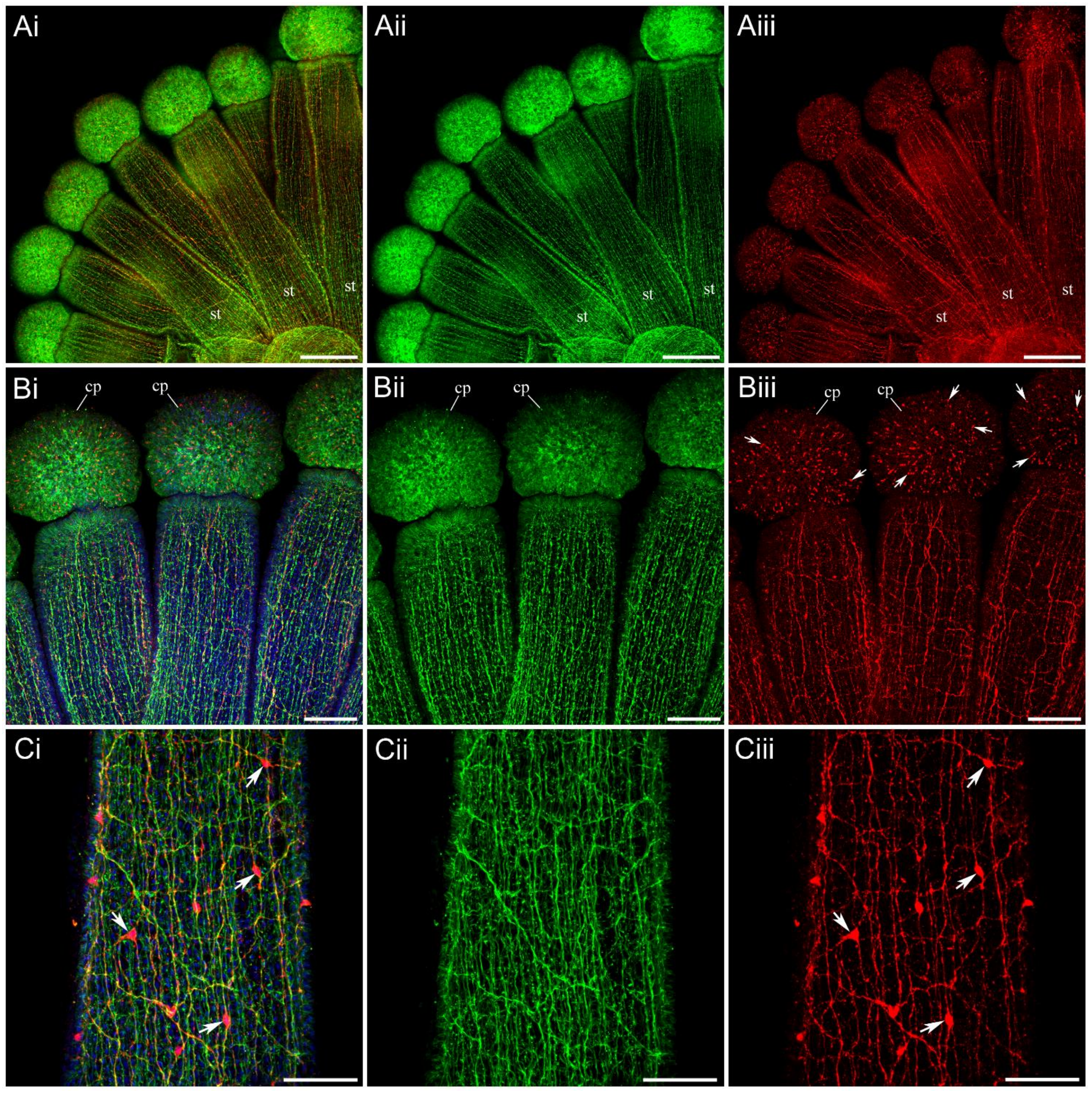
Neural nets in the secondary tentacles (*st*) show both tubulin IR (green) and FMRFa IR (red). **Ai** – double-labeling; **Aii** – green channel shows tubulin IR only; **Aiii** – red channel shows FMRFa IR only. **Bi** – Double-labeling at higher magnification; **Bii** – green channel shows tubulin IR only; **Biii** – red channel shows FMRFa IR only. Note that the FMRFa-ir labeling pattern differs from that of tubulin-ir labeling. Numerous FMRFa-ir cells (red, indicated by arrows) in the surface area of the spherical capitum (*cp*; tentacle terminal knob) are presumably sensory cells. **C** – High magnification of the neural network in the middle section of the secondary tentacles (**Ci** shows double-labeling; **Cii** shows tubulin IR; **Ciii** shows FMRFa IR). Note that some neural processes are co-labeled, while others are tubulin-ir only or FMRFa-ir only. FMRFa IR also labels neural cell bodies (arrows) well, unlike tubulin IR. Scale bars: **A** - 200 µm; **B** - 100 µm; **C** - 50 µm.

**Figure 7.**
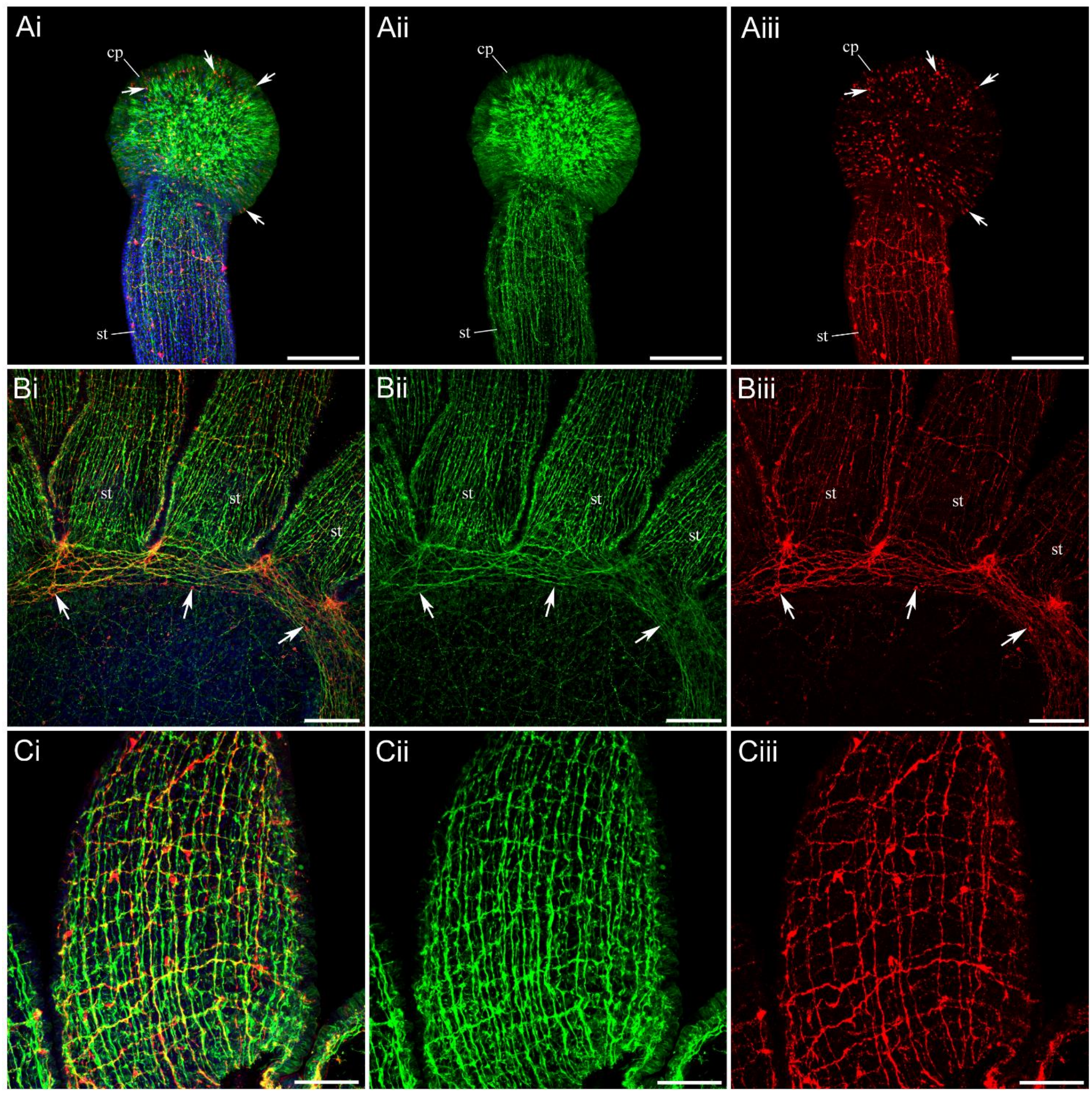
Tubulin-ir and FMRFa-ir neural nets at the distal end and at the base of the secondary tentacles (*st*). **A** – Each secondary tentacle ends in a spherical knob or capitum (*cp*). A prominent feature of the capitum is a number of small FMRFa-ir sensory-like cells in its surface epithelial layer (arrows). **Ai** – Double-labeling; **Aii** - tubulin IR; **Aiii** – FMRFa IR. **B** – The neural systems of all secondary tentacles in one group are morphologically connected at their base to a dense neural plexus (arrows) consisting of both tubulin-ir and FMRFa-ir neural processes. **C** – Higher magnification of the tubulin-ir and FMRFa-ir neural networks at the base of the secondary tentacles. Their patterns do not fully overlap. Some neural processes are co-labeled, while others are tubulin-ir-only or FMRFa-ir-only. **Cii** is a tubulin-only (green) channel of **Ci**, while **Ciii** is an FMRFa-only (red) channel of **Ci**. Scale bars: **A, B**: 100 µm; **C**: 50 µm.

The neural networks of all secondary tentacles within one cluster are morphologically connected at their base, where they meet the arm, via a dense neural plexus at the arm’s tip (Fig. 7B, 8). Westlake and Page (2017) suggested that this network is exclusively FMRFa-ir. However, we also identified many tubulin-ir processes in this plexus, although most of those processes are indeed FMRFa-ir only (Fig. 7B). This dense neural plexus at the base of each cluster of secondary tentacles and at the tip of each arm presumably helps coordinate activity among individual tentacles in the cluster and process their sensory input. This neural plexus also connects to the well-defined neural tract or pathway that runs along the calyx margin (Fig. 8B) and will be described later.

**Figure 8.**
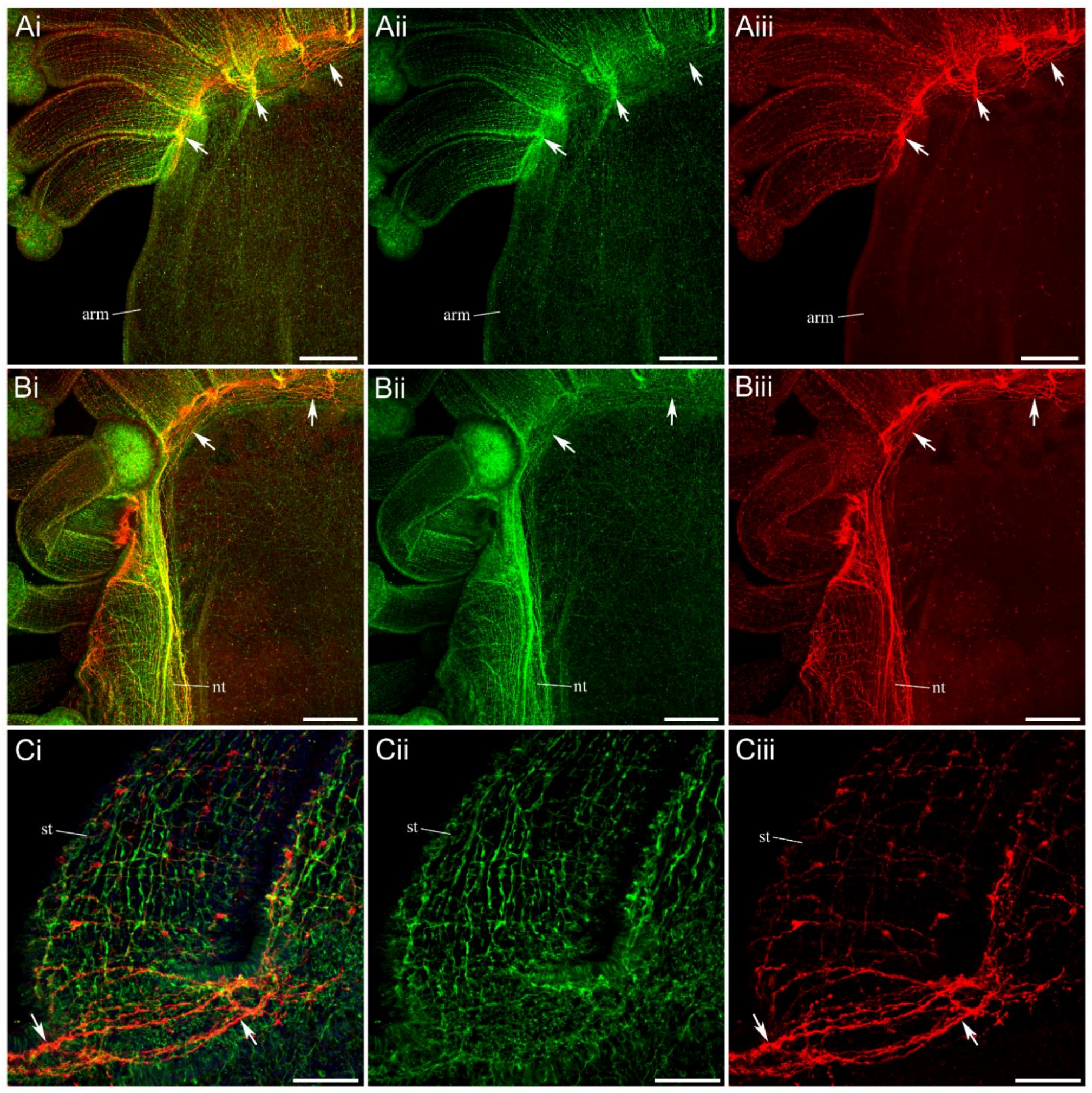
A dense neural plexus with predominantly FMRFa-ir fibers (arrows) is located at the base of the secondary tentacles grouped into tight clusters at the distal end of each arm. **Ai** – Double-labeling; **Aii** – green channel shows tubulin IR only; **Aiii** – red channel shows the FMRFa IR only. **B** - This neural plexus (arrows) is connected to the neural tract (*nt*) that runs along the margin of the calyx. **Bi** – Double-labeling; **Bii** – tubulin IR channel; **Biii** – FMRFa IR channel. **C** – High magnification of the tubulin-ir and FMRFa-ir neural networks at the base of the secondary tentacles (*st*). Arrows point to FMRFa-ir neural fibers from the neural plexus. Note that the tubulin-ir and FMRFa-ir patterns at the base of the tentacles do not fully match. **Cii** is the tubulin-only (green) channel of **Ci**, while **Ciii** is the FMRFa-only (red) channel of **Ci**. Scale bars: **A, B** - 200 µm; **C** - 50 µm.

### 3.4. Innervation of the Anchors

Eight anchors located between the eight arms (Fig. 1), represent the modified primary tentacles (Hirano, 1986; Wietrzykowski, 1912) and serve as adhesive pads for locomotion and sensory functions. Tubulin antibodies intensely stained the entire anchor body, presumably because they were binding to the glandular cells and numerous short, cilia-like structures (adhesive filaments?) across its surface, thus masking any possible neural labeling (Fig. 9, 10). FMRFa-ir labeling was more informative. Although much of the anchor body lacks FMRFa-ir innervation, a well-formed plexus of FMRFa-ir neurons and processes is present at its distal end (Fig. 9). This FMRFa-ir neural plexus lies in the area where the tentacle remnant was during development and beneath the small clearing between glandular cells.

**Figure 9.**
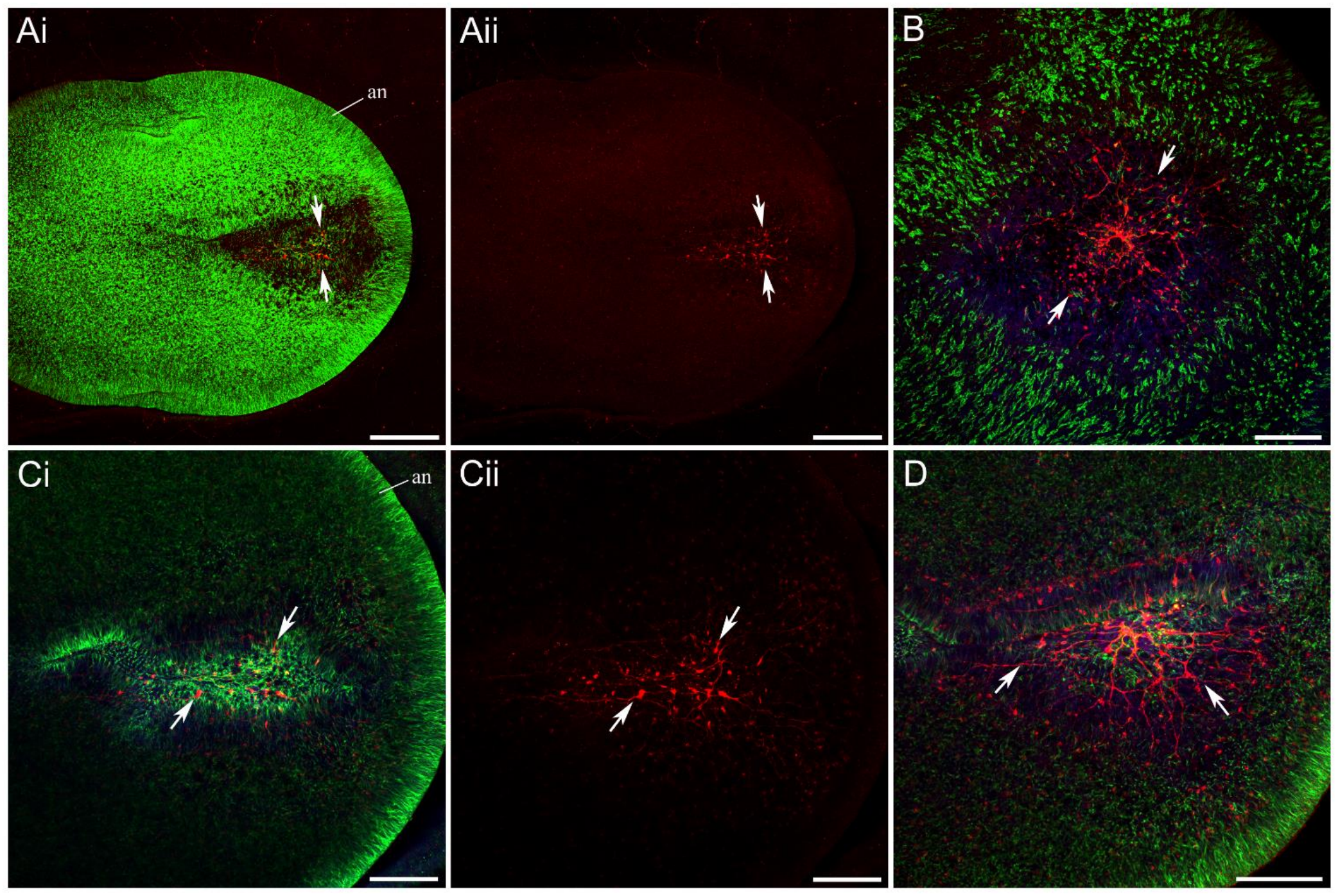
Nervous system in the *Haliclystus* anchors (*an*). Most of the anchor’s body lacks significant FMRFa-ir innervation. However, a plexus of FMRFa-ir (red) neurons and processes (arrows) is located at the distal end of each anchor where the tentacle remnant and the clearing in the layer of glandular cells are located. **Ai** – double-labeling; **Aii** – red FMRFa-ir channel of **Ai**. **B** – Different view of the FMRFa-ir neural plexus from the distal end. **Ci** – Double labeling at higher magnification; **Cii** – red channel of **Ci** showing the FMRFa-ir neural plexus. **D** – Different high-magnification view of the FMRFa-ir neural plexus in an anchor. Tubulin IR (green) brightly labels dense short cilia-like structures at the anchor surface. Scale bars: **A** - 200 µm; **B, C, D** - 100 µm.

**Figure 10.**
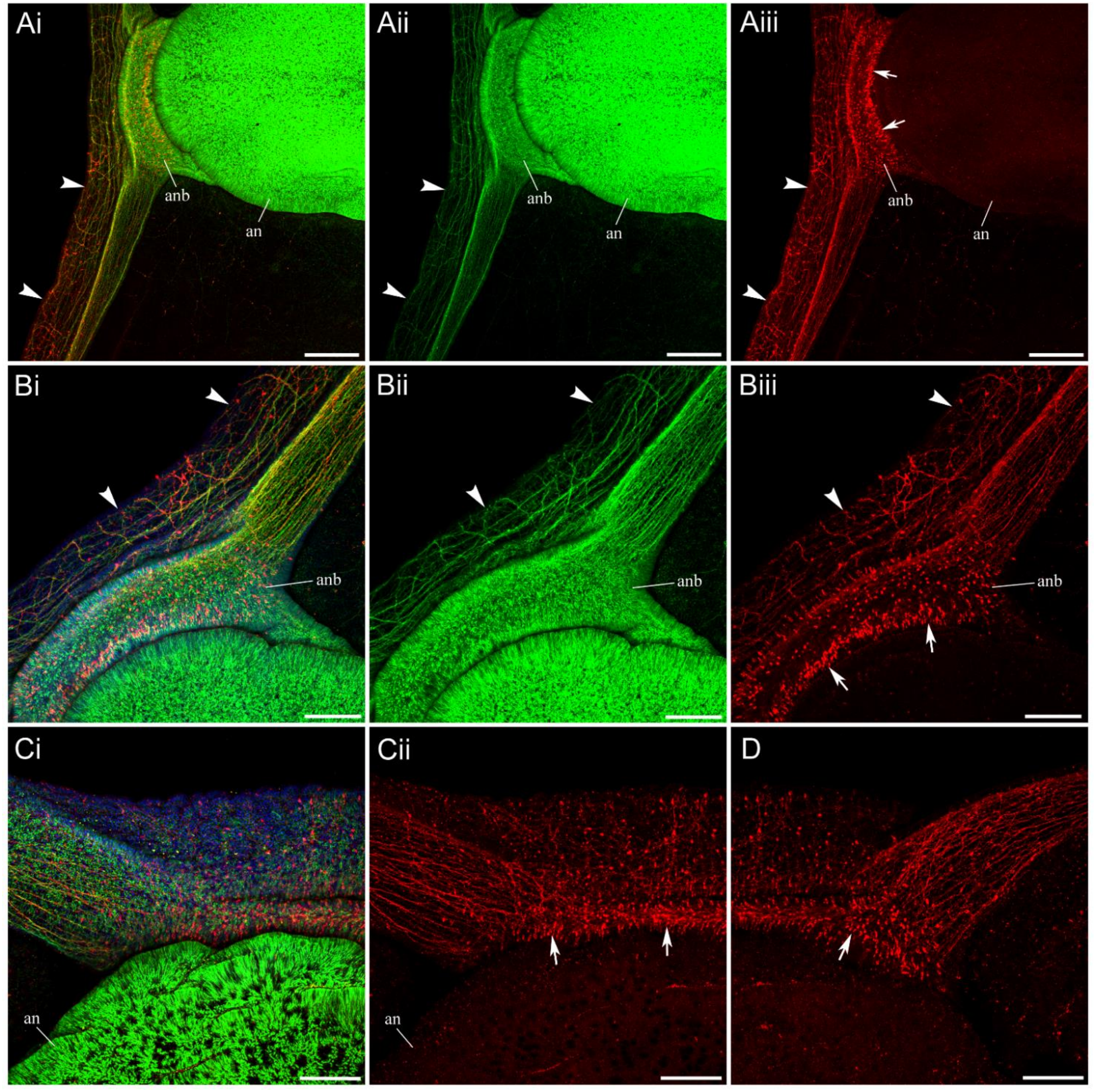
The base of each anchor (*an*), which is connected to the calyx margin (indicated by arrowheads) between neighboring arms, is densely innervated. **Ai** – Double-labeling; **Aii** – green channel shows the tubulin IR only; **Aiii** – red channel shows the FMRFa IR only. The anchor base (*anb*) contains numerous small neurons that are primarily FMRFa-ir (arrows). Numerous tubulin-ir and FMRFa-ir neural processes also run along the calyx margin. **Bi** – Double-labeling at higher magnification; **Bii** – green channel shows tubulin IR only; **Biii** – red channel shows FMRFa IR only. **Ci** – Double-labeling at higher magnification; **Cii** – FMRFa-IR channel (red) of **Ci**, focusing on the FMRFa-IR network of neurons and their processes in the anchor base (*anb*). **D** – Red channel with FMRFa IR at the anchor base. The anchor body is brightly labeled with tubulin IR, which may mask any possible neural processes, primarily because tubulin AB binds to the numerous short cilia on its surface. Blue is nuclear DAPI labeling. Scale bars: **A** - 200 µm; **B, C, D** - 100 µm.

At the other end, the anchor base connects to the calyx margin. This anchor base contains a high concentration of small FMRFa-ir neurons across the entire attachment area (Fig. 10). The neural processes from these neurons form a dense local network that also gives rise to the neural tracts on both sides of the anchor base (Fig. 10). Each neural tract consists of a dense bundle of tubulin-ir and FMRFa-ir neural processes and runs along the calyx margin to the arm’s terminal end (Fig. 10).

### 3.5. Neural Tract at the calyx margin connects secondary tentacles and anchors

There are no central ganglia or fully formed nerves in *Haliclystus*, but a significant concentration of neural elements is present in certain areas. One such area is the calyx margin, where prominent elements of its anatomy such as anchors and secondary tentacles are located (Fig. 11A). The calyx margin has not only a higher density of the neural network associated with the marginal muscles but also a dedicated neural tract or a pathway that connects each anchor to the neighboring cluster of secondary tentacles at the end of the arm (Fig. 11). The marginal neural tract connects to the neural plexus at the base of the cluster of secondary tentacles on one side (Fig. 11D) and to the anchor base on the other side (Fig. 11E). It runs around the entire calyx and, to some extent, resembles the marginal ring nerve in adult Hydrozoa (Satterlie, 2002; Satterlie and Spencer, 1983).

**Figure 11.**
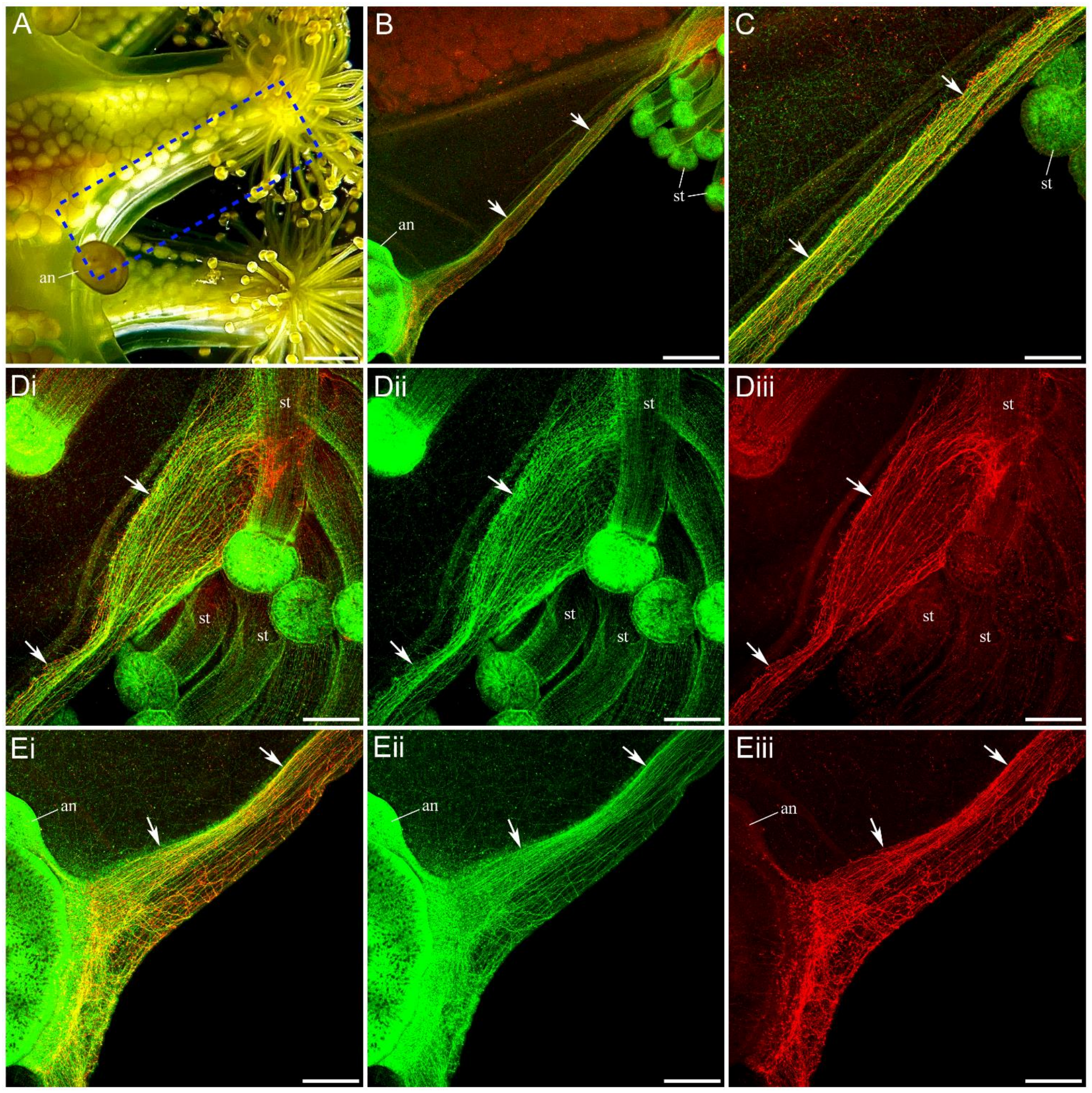
Each cluster of secondary tentacles (*st*) is connected to the neighboring anchor (*an*) and then to another arm via a neural tract (arrows) at the calyx margin, which consists of a dense bundle of tubulin-ir (green) and FMRFa-ir (red) neural processes. **A** – Image of a live animal with the blue rectangle indicating the area scanned in the following confocal images. **B** – The neural tract (arrows) between the anchor (*an*; lower left corner) and secondary tentacles (*st*; upper right corner). **C** – Higher magnification of the connecting neural tract (arrows). **Di** – Higher magnification of the connecting neural tract (arrows) near the group of secondary tentacles (*st*). **Dii** – The green channel of (**Di**) shows tubulin IR only; **Diii** – the red channel shows FMRFa IR only. **Ei** – The connecting neural tract (arrows) next to the anchor (*an*) base. Note that FMRFa IR is as dense as tubulin IR and many processes appear to be double-labeled. Scale bars: **A** – 1mm; **B** - 500 µm; **C, D, E** - 200 µm.

The marginal neural tract or pathway consists of a dense bundle of tubulin-ir and FMRFa-ir neural processes (Figs. 11, 12). The FMRFa-ir subpopulation is as dense as the tubulin-ir bundle, and many processes and neurons appear to be double-labeled. However, some neural processes are labeled only with tubulin-ir or FMRFa-ir (Fig. 12).

**Figure 12.**
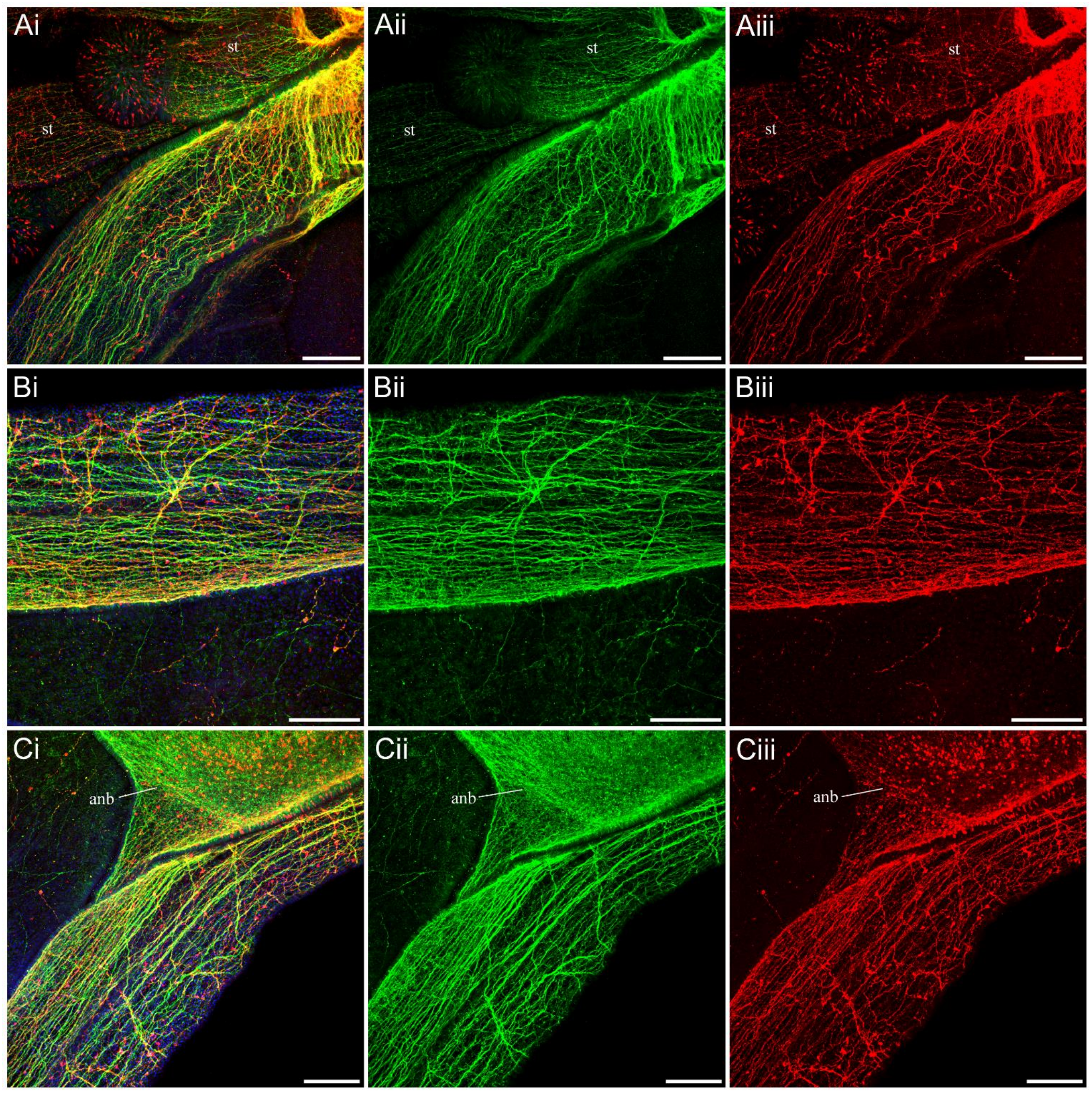
Higher magnification view of the connecting neural tract at the calyx margin. Tubulin IR – green; FMRFa IR – red; and nuclear DAPI - blue. **Ai, Aii, Aiii** – Connecting neural tract near the secondary tentacles (*st*) at the tip of the arm. Many processes are double-labeled. However, some neural processes are labeled with tubulin-ir or FMRFa-ir only. **Bi, Bii, Biii** – Connecting neural tract at the mid-section between the anchor and secondary tentacles. Many neural processes are co-labeled, while some processes are tubulin-ir only, and some neurons are FMRFa-ir only. **Ci, Cii, Ciii** – Connecting neural tract next to the anchor base (*anb*). Scale bars: 100 µm.

### 3.6. Innervation of the Manubrium and Gastric Filaments

A dense neural network covers the entire manubrium, which represents a highly sensitive sensory-effector organ (Fig. 13). The labeling pattern for tubulin IR differs markedly from that for FMRFa IR, suggesting two distinct subpopulations of neural nets (Fig. 13B, C). In double-labeling preparations, only a few processes showed co-localization (Fig. 13D, E). The edge of the manubrium (the “lips” area) is densely innervated by FMRFa-ir processes and contains many presumably sensory FMRFa-ir neurons, whereas tubulin-ir innervation is sparse (Fig. 13E).

**Figure 13.**
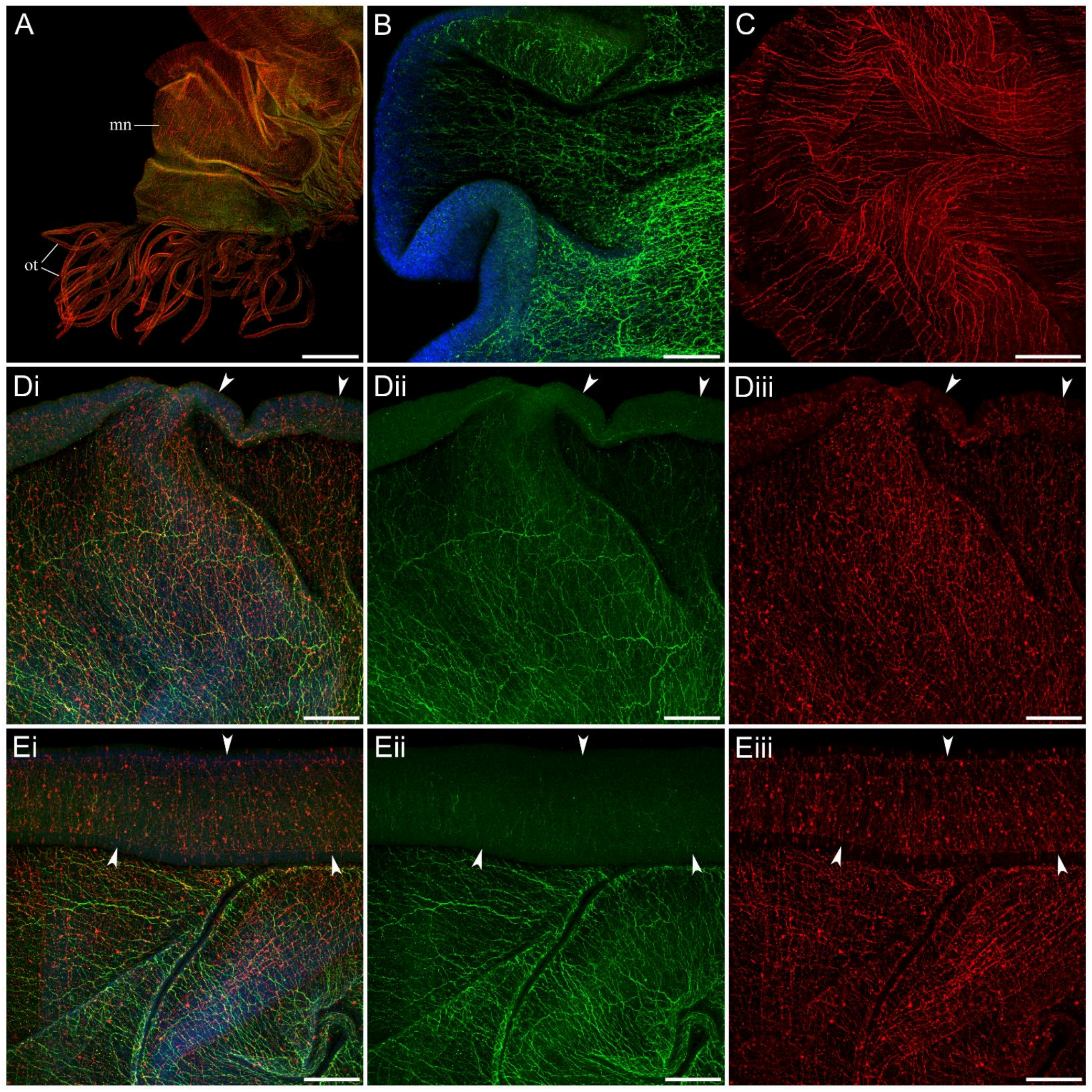
**A** – Manubrium (*mn*) and gastric filaments (*gf*) at low magnification. **B, C** – A neural net covers the entire manubrium with both tubulin-ir (green in **B**) and FMRFa-ir (red in **C**) processes. **Di** – Double-labeling of the manubrium near to the oral edge (arrowheads). **Dii** – The green channel of (**Di**) shows tubulin IR only; **Diii** – the red channel shows FMRFa IR only. **Ei** – The manubrium margin (indicated by arrowheads) is less innervated by tubulin-ir processes (green in **Eii**) and more densely innervated by the FMRFa-ir network, with numerous small FMRFa-ir neurons (red in **Eiii**). Scale bars: **A** - 500 µm; **B** - 100 µm; **C** - 200 µm; **D** - 100 µm; **E** - 100 µm.

The gastric filaments (gastric cirri), which are located in the gastrovascular cavity and some at the base of the manubrium (Fig. 13A, 14A), are also innervated by neurites that form a structured network (Fig. 14). FMRFa-ir labeling was consistently more pronounced than tubulin IR. FMRFa IR also reveals many small, presumably sensory neurons in the outer epithelial layer of the gastric filaments (Fig. 14).

**Figure 14.**
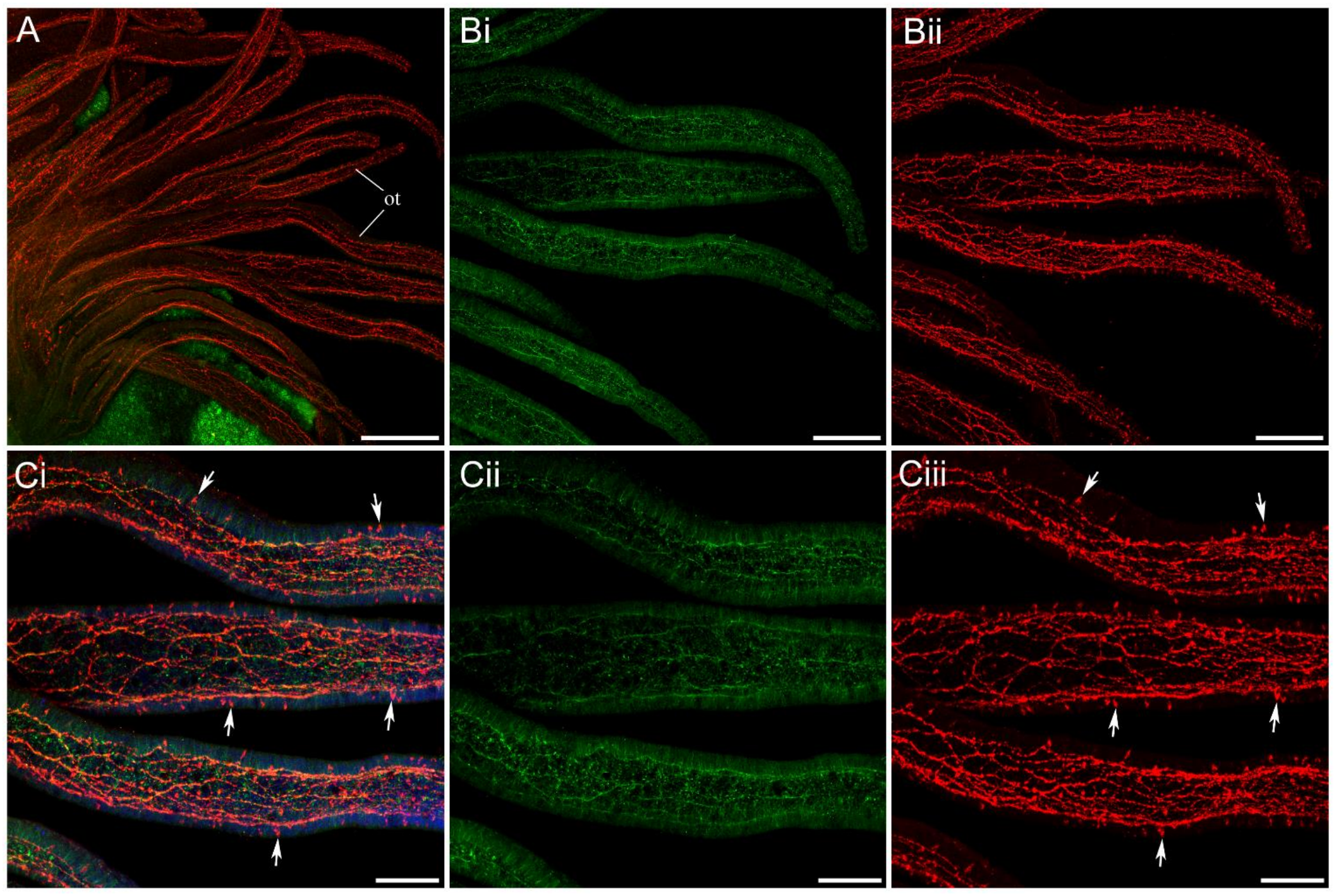
Innervation of the gastric filaments (gastric cirri) in *Haliclystus.* **A** – Numerous gastric filaments (*gf*) inside the manubrium base. The gastric filaments contain both tubulin-ir (**Bi**) and FMRFa-ir (**Bii**) neural networks. **Ci** – Higher magnification of a double-labeled preparation showing neural networks in the gastric filaments. **Cii** is the tubulin-only (green) channel of **Ci**, while **Ciii** is the FMRFa-only (red) channel of **Ci**. Note the more intense FMRFa-ir labeling, which, in addition to a neural net, contains several small FMRFa-ir-positive neurons presumably in the outer epithelial layer (arrows). Scale bars: **A** - 200 µm; **B** - 100 µm; **C** - 50 µm.

### 3.7. Innervation of the basal disk

A diffuse network of FMRFa-ir neural processes and neurons is found in the basal disk of the stalk (Fig. 15). FMRFa IR also reveals many small sensory neurons in the outer layers (Fig. 15). Tubulin IR clearly labels small clusters of nematocysts on the surface (Fig. 15Bi).

**Figure 15.**
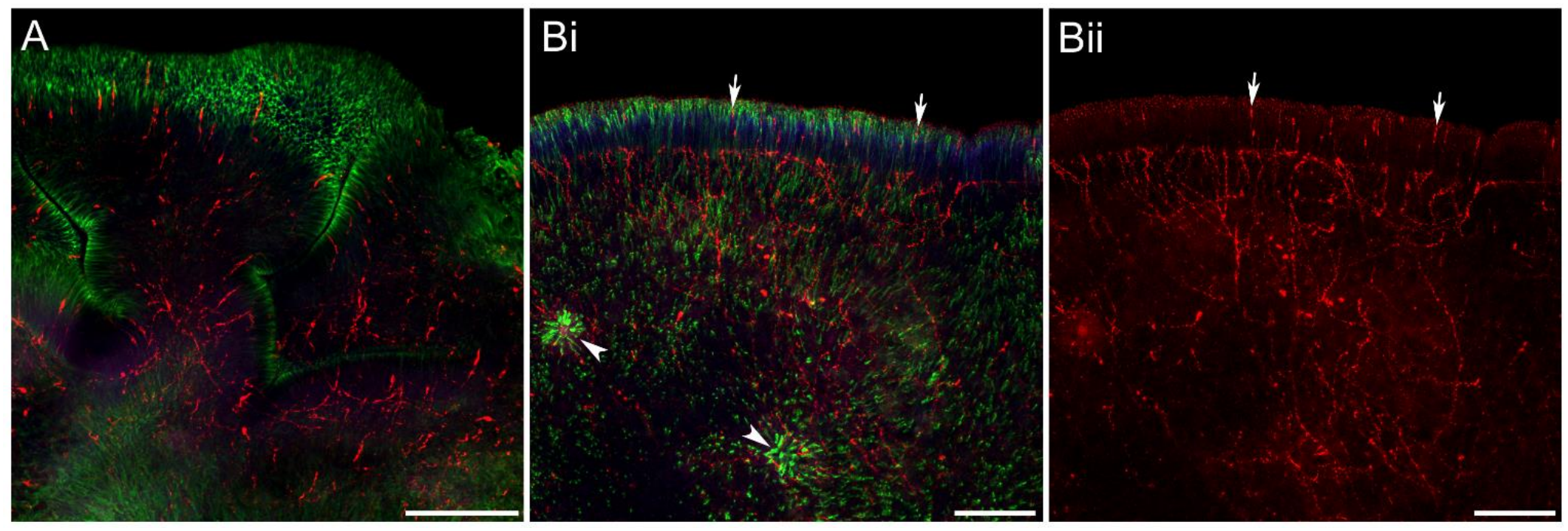
The basal disk at the end of the stalk contains a diffuse network of FMRFa-ir neural processes (red). Note also many small FMRFa-ir cells, presumably sensory, at the disk margin in the outer layers (arrows). **Bii** shows a red FMRFa-ir channel of a double-labeled preparation in **Bi**. Arrowheads in **Bi** point to nematocyst clusters. Scale bars: 100 µm.

## 4. DISCUSSION

The anatomical organization of Staurozoa combines polyp-like (aboral end) and medusa-like (oral end) features, distinguishing them from other Cnidaria. The aboral end bears the stalk with an adhesive disk. The oral end is represented by the medusa-like calyx with eight extended arms bearing clusters of secondary tentacles and contains the gonads, a medusoid manubrium, and modified primary tentacles at the margin - anchors, which serve as adhesive pads and also could be functionally homologous to the sensory rhopalia in scyphozoans and cubozoans (Nakanishi et al., 2009). Compared with hydrozoan polyps, staurozoans employ alternative mechanisms for temporary attachment to the substrate, such as glandular adhesive structures on the anchors at the calyx margin. This distinct architecture reflects a unique Stauromedusae lifestyle and behavior, which remain poorly investigated, with only initial neuroethological observations and initial genome-scale approaches (Mays, 2026; Blaxter, 2023), not yet integrated with real-time biology and behaviors.

### Organization of the nervous system

This study builds on and expands the previously reported data on the structure of the nervous and muscular systems in adult Stauromedusae by Westlake and Page (2017). That paper provided a detailed description of the neuromuscular organization in two species, *Manania handi* and *Haliclystus sanjuanensis*. We focused exclusively on the nervous system in *Haliclystus sanjuanensis* and used two similar markers to visualize neural elements – anti-α-tubulin and anti-FMRFa antibodies. Overall, the distribution of neural elements in our study was very similar to the description provided by Westlake and Page (2017). The neural network was dense and showed substantial variability in density and orientation depending on the specific location in different organs and areas. For example, as in most cnidarians, the subumbrella region (inner surface of the calyx) was densely innervated, while the exumbrella (outer) region had a significantly lower concentration of neural elements. Such sensitive and vital structures for feeding behavior, such as clusters of secondary tentacles at the arm’s end, also had a high density of neural nets, which control their fine movements and sensory information from the prey. Using two different markers revealed distinct subpopulations of neural elements: some were immunoreactive to anti-α-tubulin antibodies (AB), some to FMRFa AB, and others were double-labeled. This suggests a possible molecular difference associated with polarity. Importantly, many sensory neurons in the surface areas were FMRFa-ir and were not labeled with tubulin IR.

In addition to confirming the neural system structure in *Haliclystus sanjuanensis*, as described by Westlake and Page (2017), we note a few differences and previously undescribed elements, which we describe here. The most noticeable feature was a neural tract (or pathway) at the calyx margin that connects the anchors and secondary tentacles at the arms’ end and runs around the entire calyx. It is not merely a higher concentration of neurons and processes over the marginal muscle (Westlake and Page, 2017). In addition to that higher density of a subepithelial neural network at the calyx margin, there was a clear neural tract consisting of numerous parallel tubulin-ir and FMRFa-ir processes running along the margin and connecting the base of each anchor with the neighboring clusters of secondary tentacles at the arms’ end (Figs. 10–12).

At the distal end of all *H. sanjuanensis* anchors, just below the adhesive pads, we observed a clearly labeled FMRFa-ir plexus of neurons and their processes. All anchors had a well-defined base that connected to the calyx margin. This anchor base contained a very high concentration of small FMRFa-ir neurons and their processes, forming a dense local network (Fig. 10). This FMRFa-ir neural network connected on both sides to the marginal neural tracts running along the calyx margin to the arms’ terminal ends (Figs. 10–12).

The neural plexus at the base of each cluster of secondary tentacles was not exclusively FMRFa-ir, as suggested by Westlake and Page (2017). It contained tubulin-ir processes and was predominantly FMRFa-ir (Fig. 7). This difference was probably due to the use of α-tubulin antibodies from different sources, even though we both used antibodies against α-tubulin.

Stauromedusae belong to the large clade Medusozoa within the phylum Cnidaria, which includes Hydrozoa, Staurozoa, Scyphozoa, and Cubozoa. Anatomically and physiologically, Staurozoa differs most from other Medusozoa, as reflected in its distinct neural architecture.

### Comparison to Hydrozoans

The combined results strongly support the idea that Staurozoa have a higher density of innervation and greater differentiation across neural systems than the studied hydrozoans (Norekian and Moroz, 2020, 2026a,b; Satterlie and Spencer, 1983; Satterlie, 2008, 2011). This might not be surprising given the more complex anatomy of staurozoans, including their eight arms, clusters of secondary tentacles, anchors, and their rich sedentary environment, which provides more sensory inputs from the substrate and surrounding objects/animals and assures a more complex behavioral repertoire with more localized body movements. One additional difference: most studied hydrozoans have a polygonal network in the subumbrella region (if they have a subumbrella network), whereas in staurozoans we do not observe a polygonal structure but rather a dense meshwork of neural fibers and cell bodies.

As an overall similarity to hydrozoans, we can note much denser innervation of the subumbrella region than of the exumbrella. Hydrozoan medusae also have tentacles at the bell margin, with intense innervation by both tubulin-ir and FMRFa-ir processes. The tentacles contain numerous nematocytes, usually at higher density in Hydrozoa than in Staurozoa. Another important correlation between stauromedusae and hydrozoans is the concentration of neural elements at the bell (calyx) margin. The marginal neural tract in *Haliclystus*, with dense tubulin-ir and FMRFa-ir neural processes, runs around the entire calyx, connects all secondary tentacles and anchors, and, at least functionally, resembles the ring nerve at the bell margin in Hydrozoa. Of course, the marginal neural tract in *Haliclystus* does not produce the rhythmic activity, as the ring nerve does in Hydrozoans generating the swim rhythm, but it similarly provides a fast connection between different areas and structures, such as tentacles or anchors, around the calyx. This similarity in neural concentration at the bell margin is evident.

### Comparison to Scyphozoa and Cubozoa

Scyphomedusae and cubomedusae have a subumbrella nerve net that conducts signals from the marginal pacemaker centers in rhopalia to the swim muscles and serves as a motor distribution system for swimming (Horridge, 1956; Eichinger and Satterlie, 2014; Satterlie and Eichinger, 2014; Nakanishi et al., 2009). This “motor nerve net”, or “through-conducting nerve net” is labeled with antibodies against tubulin (Fig. 16; see Eichinger and Satterlie, 2014; Satterlie and Eichinger, 2014; Nakanishi et al., 2009). Scyphomedusae also have a second “diffuse nerve net” that serves a sensory function, including signals to rhopalia, innervates smooth muscles of the manubrium and tentacles, and provides secondary innervation to the swim muscles. This diffuse nerve net is labeled with antibodies against FMRFamide (Anderson et al., 1992; Nakanishi et al., 2009; Satterlie and Eichinger, 2014). In cubomedusae, the FMRFa-ir nerve net is mostly located around the margin of the bell and rhopalia, but it does not directly innervate the swim muscle (Eichinger and Satterlie, 2014).

**Figure 16.**
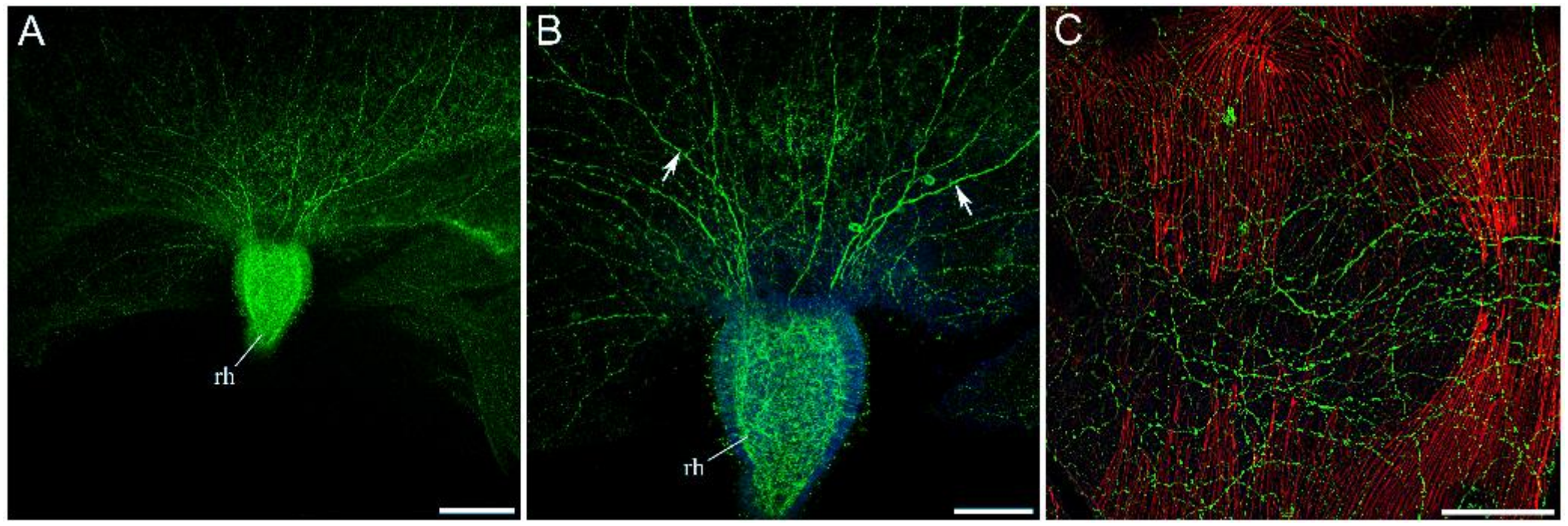
Tubulin-ir (green) neural elements in the Scyphomedusae *Cyanea* (small animals, 3 cm in diameter). **A, B** - Rhopalia (rh) at the bell margin. A dense network of tubulin-ir neural processes is located inside rhopalia (rh). Several large and small tubulin-ir neural processes also connect rhopalia with the rest of the neural system (arrows). **C** – Tubulin-ir (green) neural network in the subumbrella. Muscles are labeled with phalloidin in red. Scale bars: **A** -200 µm; **B, C** - 100 µm.

Anchors in *Haliclystus* function as adhesive structures during locomotion and also serve a sensory role. Anchors in Stauromedusae, as well as rhopalia in scyphomedusae and cubomedusae, develop from primary tentacles, and it is hypothesized that anchors are homologous to rhopalia (Kassianow, 1901; Wietrzykowsky, 1912; Thiel, 1966; Marques and Collins, 2004; Nakanishi et al., 2009). Figure 16 shows tubulin IR labeling of rhopalia in Scyphomedusae *Cyanea*. Rhopalia in scyphomedusae and cubomedusae contain the pacemakers that generate the swimming rhythm and control swim muscle contractions (Horridge, 1959).

Staurozoans’ complex anatomy and behavior, especially feeding and avoidance/locomotion, require a very complex and diverse neural system that rivals, in some respects, the complexity of the nervous system in other Cnidarian groups. Given the lack of reliable molecular markers, we avoid speculating on the homology of neuronal elements across cnidarian classes for now, as this requires extensive molecular, transmitter, and neuropeptide mapping of neural elements across species, which will be the subject of future research.

## Acknowledgments

We thank the Friday Harbor Laboratory for its excellent microscopy facilities. This research was supported by the National Science Foundation grant (IOS-2341882) and the National Institutes of Health grant (5R01NS11449) awarded to LLM.

## Conflict of interest

None of the authors has any known or potential conflict of interest including any financial, personal, or other relationships with other people or organizations within three years of beginning the study that could inappropriately influence, or be perceived to influence, their work.

## Notes

### Competing Interest Statement

The authors have declared no competing interest.

